# ROBO1 surface expression identifies and enriches Wnt^+^ adipocyte precursors

**DOI:** 10.64898/2026.12.02.770873

**Authors:** Cong Gu, Qinghuang Tang, Liwen Li, YiPing Chen

**Affiliations:** Department of Cell and Molecular Biology, Tulane University, New Orleans, LA 70118, USA; Department of Biological Sciences, University at Buffalo, Buffalo, NY 14260, USA

## Abstract

Beige adipocytes protect against obesity and type 2 diabetes, and isolating their precursors for expansion and transplantation offers a potentially safer alternative to systemic thermogenic drugs. We have previously identified Wnt⁺ adipocytes, a unique population with persistent Wnt/β-catenin signaling that initiates the beiging response by direct conversion and recruitment of beige precursor cells in mice. In order to identify specific surface markers for isolating precursor cells, we compared the transcriptomes of Wnt⁺ and Wnt⁻ adipocyte precursor cell (APC) lines and, using an integrated cell-surface screening workflow, identified ROBO1 as a candidate marker. RT-qPCR, membrane fractionation, immunocytochemistry, and flow cytometry showed that ROBO1 is expressed at the plasma membrane of Wnt⁺ but not Wnt⁻ APCs. Reanalysis of published single-cell RNA sequencing data from mouse brown adipose tissue showed that *Robo1* is expressed in a subset of *Pdgfra*⁺ APCs *in vivo*. Using a CD45⁻/CD31⁻/TER119⁻/ROBO1⁺ sorting strategy on interscapular brown adipose tissue from TCF/Lef:H2B-GFP Wnt reporter mice, we enriched primary precursors that gave rise to approximately 65% Wnt⁺ adipocytes after adipogenic induction. Furthermore, ROBO1⁺ APCs express key components of the SLIT-induced β-catenin signaling pathway. ROBO1 therefore provides a practical cell-surface marker for isolating Wnt⁺ adipocyte precursors for mechanistic study and potential cell-based therapy of metabolic disease.

## Introduction

Adipose tissue contains three types of adipocytes: white, brown, and beige^1^. White adipocytes store energy as triglycerides, whereas brown adipocytes are specialized for thermogenesis^2^. Beige adipocytes arise within white adipose tissue, contain multiple lipid droplets and abundant mitochondria, and can switch between energy storage and thermogenesis in response to environmental stimuli^3^. They develop either through de novo differentiation from resident precursors or through direct conversion of mature white adipocytes^4^. In response to cold exposure, exercise, or pharmacological agents such as β-adrenergic agonists and PPARγ activators, beige adipocytes acquire a thermogenic phenotype mediated by uncoupling protein 1 (UCP1), which contributes to body temperature maintenance, energy homeostasis, and metabolic health^5–8^. Inducing beige adipocytes is therefore a promising strategy for reducing body weight, lowering blood glucose, and improving insulin sensitivity in obesity and type 2 diabetes^9,10^. Substantial efforts have been made to identify small molecules that promote the induction of beige adipocytes, including natural, synthetic, and endogenous thermogenic compounds^11^. However, the adverse effects of these small molecules on the cardiovascular and neuronal systems are difficult to avoid, given their interaction with healthy tissues^11^. A potentially safer approach is to isolate primary beige adipocyte precursors, expand them *in vitro*, and transplant them back into patients^12^.

We have previously identified Wnt⁺ adipocytes, a novel adipocyte population driven by intracellular Wnt/β-catenin signaling, in mice and possibly in humans as well^13^. Although Wnt/β-catenin signaling generally inhibits adipogenesis^14^, persistent Wnt/β-catenin signaling is required for the survival of Wnt⁺ adipocytes^13^. Interestingly, upon cold exposure, Wnt⁺ adipocytes express UCP1 as early as day 2, and UCP1⁺ non-Wnt⁺ adipocytes subsequently appear around them, suggesting that Wnt⁺ adipocytes initiate and recruit the beiging response^13^. Consistent with this, targeted ablation of Wnt⁺ adipocytes markedly impaired beiging in mice^13^. However, Wnt⁺ adipocytes make up only about 7% and 17% of adipocytes in inguinal white adipose tissue (iWAT) and interscapular brown adipose tissue (iBAT) in adult male mice, respectively^13^. Because mature adipocytes are post-mitotic and difficult to expand, therapeutic use of Wnt⁺ adipocytes will depend on isolating their precursors. However, no markers are currently available to identify these precursors.

In adipose depots, adipocytes differentiate from precursor cells within the heterogeneous stromal vascular fraction (SVF)^15^, and distinct precursor lineages give rise to adipocytes with different fates. DPP4⁺ cells are upstream progenitors that give rise to committed preadipocytes, such as ICAM1⁺ cells, which differentiate into mature adipocytes^16^. Myf5^+^ and Pax3^+^ lineages contribute to brown and white adipocytes, and CD34⁺ precursors produce metabolically distinct adipocytes^17,18^. Several cell-surface markers of beige adipocyte precursors, including CD137, TMEM26, and CD81, have also been identified and used to isolate these cells from adipose tissue^19,20^. However, no surface marker has been identified for the precursors of Wnt⁺ adipocytes. In this study, we compared the transcriptomes of our previously established Wnt⁺ and Wnt⁻ adipocyte precursor cell (APC) lines and used an integrated screening workflow to identify roundabout guidance receptor 1 (ROBO1) as a candidate cell-surface marker. We show that ROBO1 is expressed at the plasma membrane of Wnt⁺ but not Wnt⁻ APCs, and that *Robo1* is expressed in a subset of *Pdgfra*⁺ APCs *in vivo*. Sorting lineage-negative (Lin⁻) ROBO1⁺ cells from mouse iBAT-SVF enriches precursors that give rise to Wnt⁺ adipocytes. Finally, single-cell RNA sequencing (scRNA-seq) analysis shows that ROBO1⁺ APCs express key components of the SLIT-induced β-catenin signaling pathway. Together, these findings establish ROBO1 as a cell-surface marker for isolating Wnt⁺ APCs.

## Results

### Integrated screening identifies ROBO1 as a candidate cell-surface marker of Wnt⁺ APCs

Adipogenesis is a multistep process in which mesenchymal stem cells (MSCs) commit to the adipocyte lineage and progress through precursor stages before differentiating into mature adipocytes^21,22^. We have recently identified Wnt⁺ adipocytes, a previously unrecognized adipocyte population driven by intracellular Wnt/β-catenin signaling, which initiate the beiging response and regulate systemic glucose homeostasis in mice^13^. However, efforts to characterize the cellular intermediates between MSCs and mature adipocytes, including the precursors of Wnt⁺ adipocytes, have been hampered by the lack of specific cell-surface markers for identifying and prospectively isolating these cells *in vivo*. To identify potential cell-surface markers of Wnt⁺ APCs, we performed bulk RNA sequencing on the Wnt⁺ and Wnt⁻ APC lines that we established previously^13^. DESeq2 analysis^23^ identified 1,516 significant differentially expressed genes (DEGs; adjusted *P* < 0.001, |log₂FC| > 1). Of these, 732 were up-regulated and 784 down-regulated in Wnt⁺ APCs (Fig. 1A). Gene Ontology (GO) enrichment analysis showed that the DEGs were enriched in terms related to the Wnt signaling pathway, mesenchyme development, fat cell differentiation, and adaptive and cold-induced thermogenesis (Fig. 1B). This is consistent with the identity of Wnt⁺ APCs as precursors of thermogenic Wnt⁺ adipocytes^13^. Notably, the DEGs were also enriched in neural guidance-related terms, including positive regulation of cell projection organization and axon guidance (Fig. 1B). This suggests that axon guidance receptors are differentially expressed between the two precursor populations. Because we sought cell-surface markers that could be used to isolate live Wnt⁺ APCs, we developed an integrated workflow to prioritize the 732 genes up-regulated in Wnt⁺ APCs (Fig. 1C). Of these genes, 233 were directly annotated to the GO cellular-component term plasma membrane (GO:0005886) and 55 to cell surface (GO:0009986), with 44 genes annotated to both. All 233 plasma-membrane genes were further annotated with ProteINSIDE^24^ for subcellular localization, secretion prediction, and protein identity. We then reviewed their membrane topology to keep proteins with transmembrane or GPI anchoring and extracellular domains accessible to antibodies. Candidates were ranked by a composite score that combines the normalized difference in base mean expression, log₂ fold change, and adjusted *P* value (see Methods), and by whether antibodies suitable for live-cell surface staining were available. Among the 233 plasma-membrane candidates, *Htr7* had the highest composite score, and *Robo1* ranked 11th (Fig. 1D). Among the 44 dual-GO candidates, *Robo1* ranked second, after *Sfrp1*, which encodes a secreted Wnt antagonist rather than a membrane-anchored receptor (Fig. 1E). Based on their composite scores and antibody availability, HTR7 and ROBO1 were selected for experimental validation. Although RT-qPCR and immunocytochemistry confirmed higher HTR7 expression in Wnt⁺ APCs than in Wnt⁻ APCs, flow cytometry did not detect HTR7 on the cell surface (Fig. S1A–D). HTR7 is therefore unsuitable as a surface marker for isolating live Wnt⁺ APCs, and we focused on ROBO1. ROBO1 is a single-pass transmembrane receptor of the evolutionarily conserved Roundabout family^25^. Binding of ROBO1 to its SLIT ligands regulates multiple biological processes, including axon guidance, angiogenesis, organogenesis, cell proliferation, and the division mode of stem cells^25–29^. In adipose tissue, SLIT3 released from M2-like macrophages binds ROBO1 on sympathetic neurons and stimulates norepinephrine release, which promotes beiging and thermogenesis in iWAT^30^. This finding suggests the involvement of ROBO1 in the beiging response.

**Figure 1.**
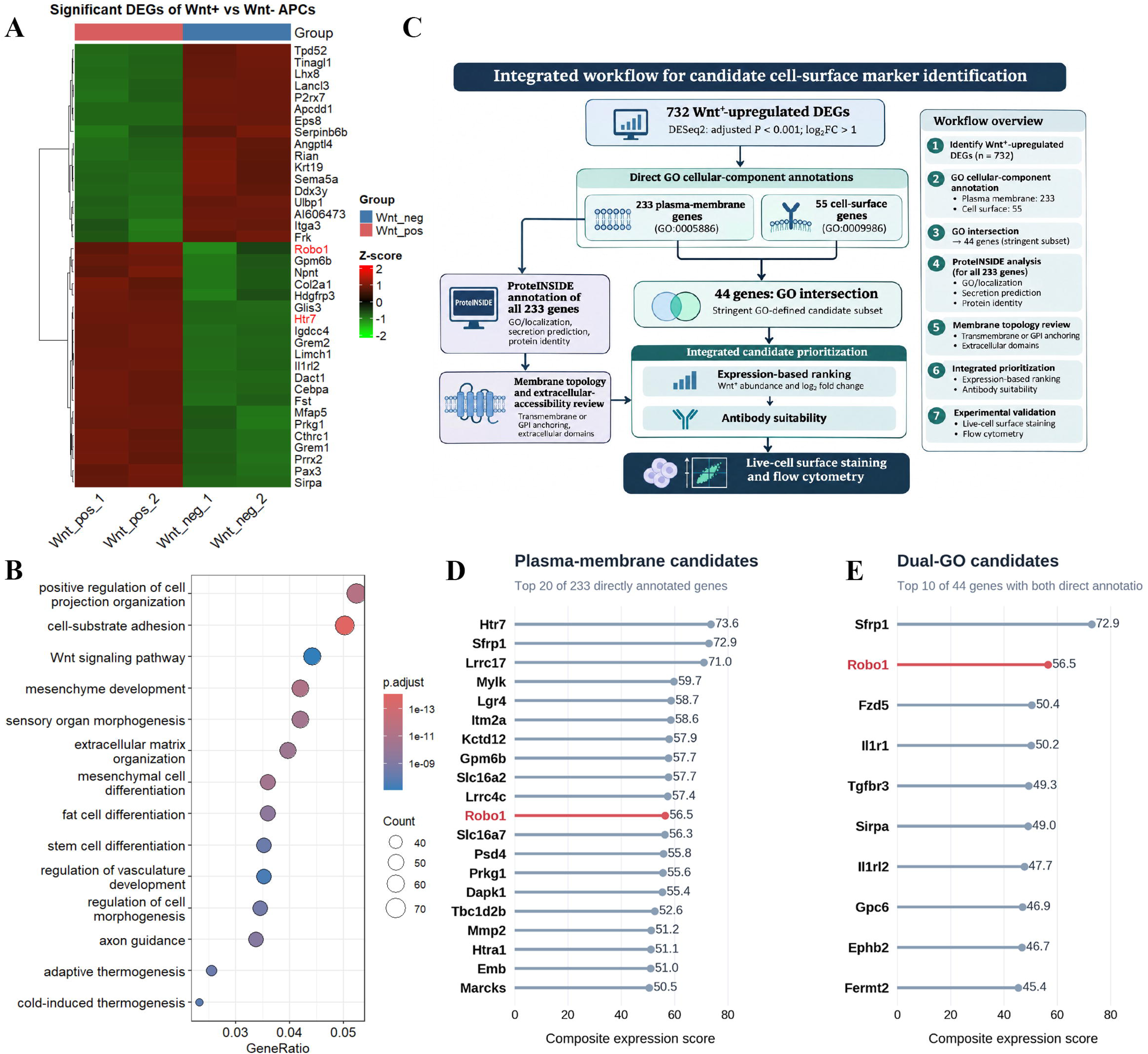
Integrated screening for cell-surface markers that distinguish Wnt^+^ adipocyte precursor cells (APCs). (**A**) Heatmap of representative significant differentially expressed genes (DEGs; adjusted *P* < 0.001, |log₂FC| > 1) between Wnt^+^ and Wnt^-^ APCs (n = 2 per group). Values are row-scaled *Z*-scores. *Robo1* and *Htr7* are highlighted in red. (**B**) Gene Ontology (GO) biological process enrichment of the significant DEGs. (**C**) Schematic of the workflow for prioritizing genes up-regulated in Wnt^+^ APCs as candidate cell-surface markers. The schematic was generated with ChatGPT (OpenAI; GPT-6.2 Sol) and reviewed and edited by the authors for accuracy. (**D**, **E**) Composite scores of the top candidates annotated to the GO term plasma membrane (D) or to both plasma membrane and cell surface (E). *Robo1* is highlighted in red.

### ROBO1 is specifically expressed at the plasma membrane of Wnt^+^ APC lines

We previously established Wnt⁺ and Wnt⁻ APC lines by limited dilution, with purities of 95% and 100%, respectively^13^. However, the purity of the Wnt⁺ line declined with continued passaging. We therefore used flow cytometry-based single-cell sorting to derive clonal lines from each original line. To minimize clonal variation, four clones from each line were expanded and pooled into Wnt⁺ and Wnt⁻ mixed lines. RT-qPCR showed that *Robo1* mRNA was approximately 40-fold higher in Wnt⁺ APCs than in Wnt⁻ APCs (Fig. 2A). Western blot analysis of subcellular fractions detected ROBO1 only in the membrane fraction of Wnt⁺ APCs, and not in their cytosolic fraction or in either fraction of Wnt⁻ APCs (Fig. 2B). Consistent with this, immunocytochemistry detected ROBO1 in Wnt⁺ APCs but not in Wnt⁻ APCs (Fig. 2C). To confirm the presence of ROBO1 protein on the cell surface, we performed flow cytometry on Wnt⁺ and Wnt⁻ APCs. Wnt⁺ APCs showed a uniform shift in ROBO1 fluorescence compared with secondary-antibody and unstained controls, whereas ROBO1 staining in Wnt⁻ APCs was indistinguishable from controls (Fig. 2D). Together, these results show that ROBO1 is expressed and present at the plasma membrane of essentially all Wnt⁺ APCs but is undetectable in Wnt⁻ APCs.

**Figure 2.**
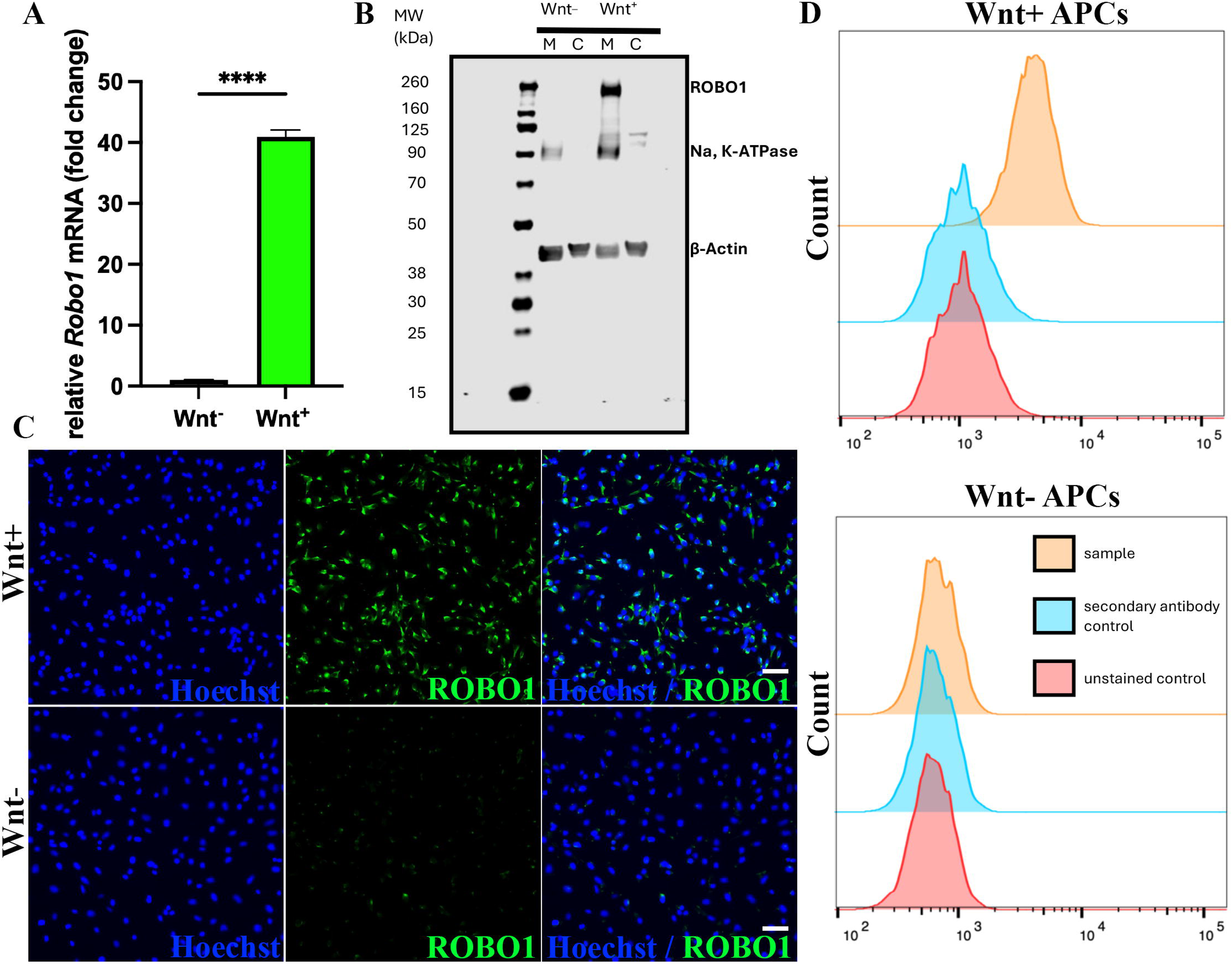
ROBO1 is specifically expressed at the plasma membrane of Wnt^+^ APCs. (**A**) RT-qPCR analysis of *Robo1* mRNA in Wnt^+^ and Wnt^-^ APCs. Data are mean ± SEM. (**B**) Western blot of ROBO1 in membrane (M) and cytosolic (C) fractions of Wnt+ and Wnt- APCs. Na^+^/K^+^-ATPase was used as a marker for membrane fractions. β-actin was used as a loading control. (**C**) Representative immunocytochemistry images of ROBO1 (green) in Wnt^+^ and Wnt^-^ APCs. Nuclei were counterstained with Hoechst 33342 (blue). (**D**) Representative flow cytometry histograms of ROBO1 surface staining in Wnt^+^ and Wnt^-^ APCs. Orange, ROBO1-stained sample; blue, secondary antibody-only control; red, unstained control. Scale bars, 100 μm. n = 3 independent experiments for all panels. Data are shown as mean ± SEM. \*\*\*\**P <* 0.0001, unpaired Student’s *t*-test.

### *Robo1* is expressed in a subset of *Pdgfra*⁺ APCs *in vivo*

To determine whether *Robo1* is expressed by APCs *in vivo*, rather than only in cultured cell lines, we analyzed a published scRNA-seq dataset of freshly isolated iBAT-SVFs from male C57BL/6J mice housed at room temperature^31^. Unsupervised clustering with Seurat^32^ identified 15 major cell types (Fig. 3A), annotated by canonical markers (Fig. 3B). These included two APC populations: *Pdgfra*⁺ APCs (*Pdgfra*+_APC; marked by *Pdgfra*, *Ly6a*, and *Cd34*) and *Trpv1*⁺ APCs (*Trpv1*+_APC; marked by *Trpv1*, *Acta2*, and *Myh11*). *Robo1* expression was largely confined to the stromal compartment and was most prominent in the *Pdgfra*+_APC cluster (Fig. 3C). Quantification showed that 8.27% of *Pdgfra*⁺ APCs expressed *Robo1*, compared with 0.23% of *Trpv1*⁺ APCs, 0.35% of vascular smooth muscle (VSM) cells, and 0.22% of endothelial cells (Fig. 3D). Joint kernel density estimation further confirmed the co-expression of *Robo1* and *Pdgfra* within the *Pdgfra*+_APC cluster (Fig. 3E). These results indicate that *Robo1* is expressed *in vivo* in a subset of *Pdgfra*⁺ APCs, consistent with ROBO1 marking a minor precursor population such as Wnt⁺ APCs.

**Figure 3.**
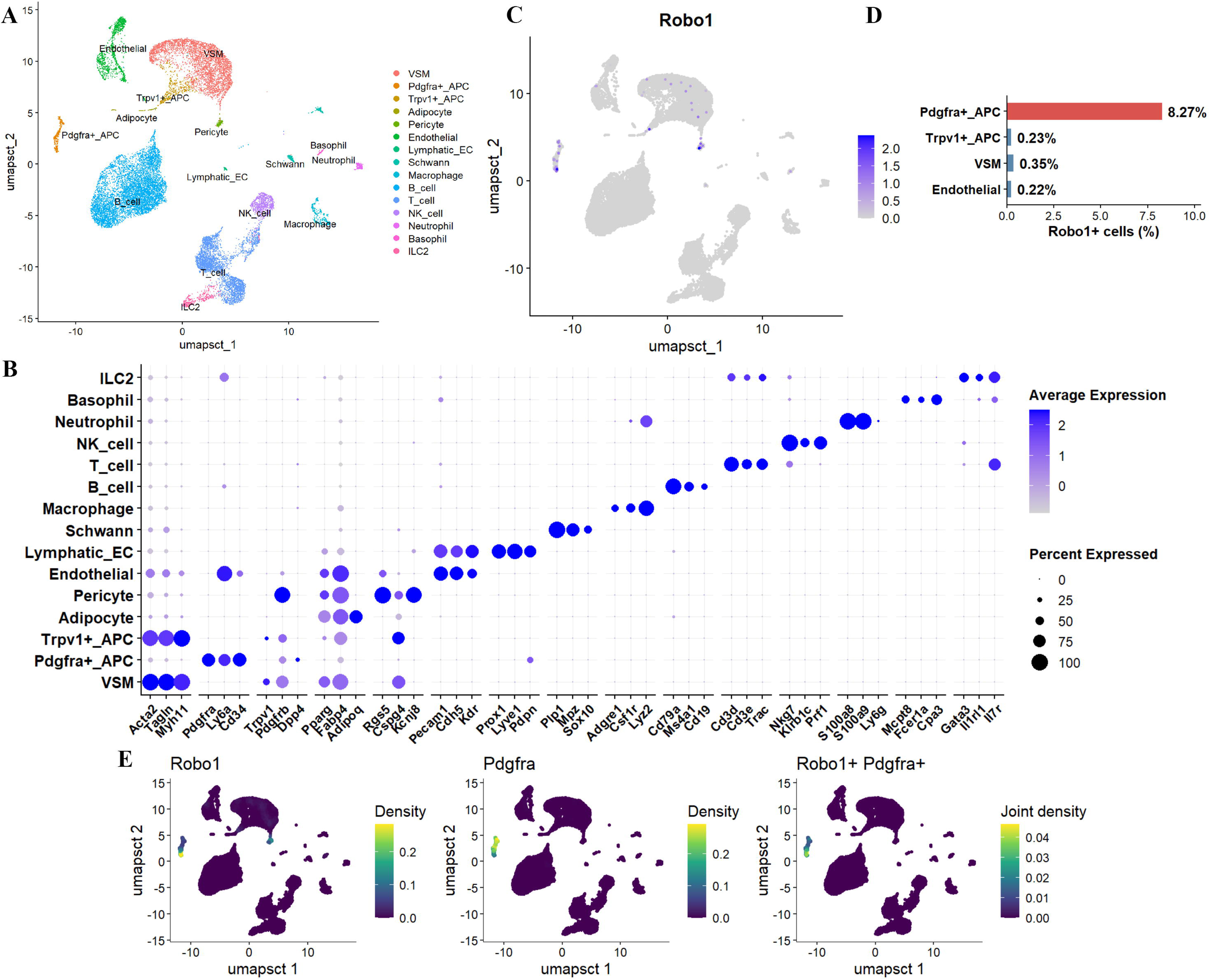
scRNA-seq analysis reveals enriched *Robo1* expression in *Pdgfra*⁺ APCs *in vivo*. (**A**) Uniform manifold approximation and projection (UMAP) visualization of major cell types identified by single-cell RNA sequencing (scRNA-seq) of the stromal vascular fraction of interscapular brown adipose tissue (iBAT-SVF). (**B**) Dot plot of canonical marker genes across cell types. Dot size shows the percentage of cells expressing each gene, and color shows scaled average expression. (**C**) Feature plot of *Robo1* expression across major cell types. (**D**) Percentage of *Robo1*⁺ cells among *Pdgfra*+_APC, *Trpv1*+_APC, VSM, and Endothelial cells. (**E**) Joint kernel density estimation of *Robo1* and *Pdgfra* expression reveals their co-expression in *Pdgfra*+_APC. VSM, vascular smooth muscle; Lymphatic_EC, lymphatic endothelial cells; ILC2, group 2 innate lymphoid cells.

### Lin⁻ ROBO1⁺ sorting enriches primary Wnt⁺ APCs from mouse iBAT-SVF

ROBO1 has been reported in several cell types, including neurons, monocytes, macrophages, neutrophils, dendritic cells, and endothelial cells^33–37^. Isolating primary Wnt⁺ APCs on the basis of ROBO1 therefore requires excluding lineage-committed cells. The established markers CD45, CD31, and TER119 (Lin) separate adipocyte progenitors from hematopoietic, endothelial, and erythroid cells^38,39^. We therefore used a combined CD45⁻/CD31⁻/TER119⁻/ROBO1⁺ (Lin⁻ ROBO1⁺) sorting strategy to isolate primary Wnt⁺ APCs. Because Wnt⁺ adipocytes are most abundant in iBAT^13^, we freshly isolated iBAT-SVFs from TCF/Lef:H2B-GFP Wnt reporter mice^40^ housed at room temperature and analyzed them by flow cytometry. After exclusion of debris, doublets and dead cells, Lin⁻ROBO1⁺ cells made up approximately 5.66% of live single iBAT-SVF cells, compared with less than 0.7% in the isotype and other controls (Fig. 4A). We then sorted Lin⁻ ROBO1⁺ and Lin⁻ ROBO1⁻ cells and induced them to undergo adipogenic differentiation. Approximately 65% of the nuclei in cultures derived from Lin⁻ ROBO1⁺ cells were GFP⁺, whereas almost no GFP⁺ nuclei were detected in cultures derived from Lin⁻ ROBO1⁻ cells (Fig. 4B, C). These results demonstrate that Lin⁻ ROBO1⁺ sorting enriches primary precursors that give rise to Wnt⁺ adipocytes.

**Figure 4.**
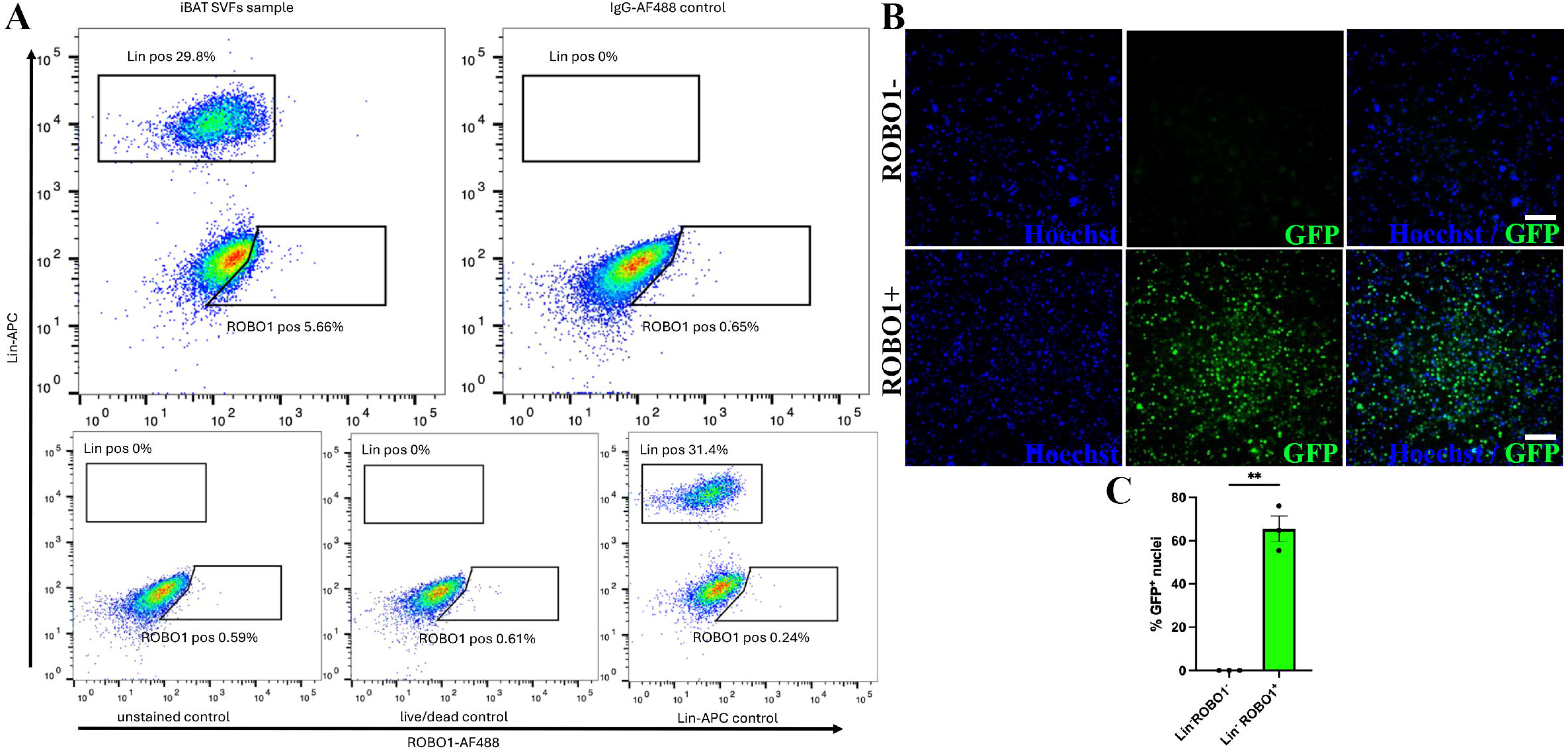
ROBO1 expression in primary cells from the stromal vascular fraction (SVF) of interscapular brown adipose tissue (iBAT-SVF). (**A**) Representative flow cytometry plots of iBAT-SVF cells stained for lineage markers (Lin: CD45, CD31 and TER-119; APC) and ROBO1 (AF488). Cells were first gated to exclude debris (FSC-A/SSC-A) and doublets (FSC-H/FSC-A; SSC-H/SSC-A), and dead cells were excluded with LIVE/DEAD Fixable Violet Dead Cell Stain. Plots show live single cells. The top row shows the stained iBAT-SVF sample and the IgG-AF488 isotype control. The bottom row shows the unstained, viability-dye-only and Lin-APC single-stain controls. (**B**) Representative fluorescence images of Lin^-^ ROBO1^-^ (top) and Lin^-^ ROBO1^+^ (bottom) cells after adipogenic differentiation. Lin⁻ ROBO1⁺ cells gave rise to GFP⁺ (green) Wnt^+^ adipocytes, whereas Lin⁻ ROBO1⁻ cells did not. Nuclei were counterstained with Hoechst 33342 (blue). (**C**) Percentage of GFP⁺ nuclei among total Hoechst⁺ nuclei in (**B**). Scale bars, 100 μm. n = 3 biological replicates. Data are shown as mean ± SEM. \*\**P* < 0.01, unpaired Student’s *t*-test.

### ROBO1⁺ APCs have the molecular machinery for SLIT-induced β-catenin signaling

In neural cells, SLIT binding to ROBO recruits the adaptor protein Cables, which links ROBO-associated ABL kinase to N-cadherin-bound β-catenin. ABL then phosphorylates β-catenin at Y489, releasing it from N-cadherin and allowing it to enter the nucleus and activate TCF/LEF-dependent transcription^41^. Because Wnt⁺ adipocytes are defined by persistent Wnt/β-catenin signaling^13^, we asked whether ROBO1⁺ APCs have the molecular prerequisites for this pathway. In iBAT, *Slit2* was expressed mainly in *Pdgfra*+_APC, and *Slit3* in *Pdgfra*+_APC and VSM. *Robo1* was enriched in *Pdgfra*+_APC, whereas *Robo4* was restricted to endothelial cells (Fig. 5A), consistent with a previous report^42^. We divided *Pdgfra*+_APC into *Robo1*+_APC and *Robo1*-_APC according to *Robo1* expression (Fig. 5B) and performed ligand–receptor analysis with CellChat^43^. As a positive control, CellChat recovered the previously reported SLIT3–ROBO4 signaling to endothelial cells^42^ (Fig. S2B, C). CellChat predicted that *Robo1*+_APC receive SLIT3–ROBO1 signals from multiple cell types, including autocrine signaling from *Robo1*+_APC themselves (Fig. 5C, D). In addition, *Robo1* was co-expressed with *Abl1*, *Cables1*, *Cables2*, and *Cdk5* in *Pdgfra*+_APC (Fig. S2A). Thus, ROBO1⁺ APCs have access to SLIT ligands, express ROBO1 receptor, and co-express the key components linking ROBO1 to β-catenin. Based on these findings, we propose that SLIT–ROBO1 signaling promotes β-catenin nuclear targeting in ROBO1⁺ APCs, predisposing them to differentiate into Wnt⁺ adipocytes (Fig. 5E).

**Figure 5.**
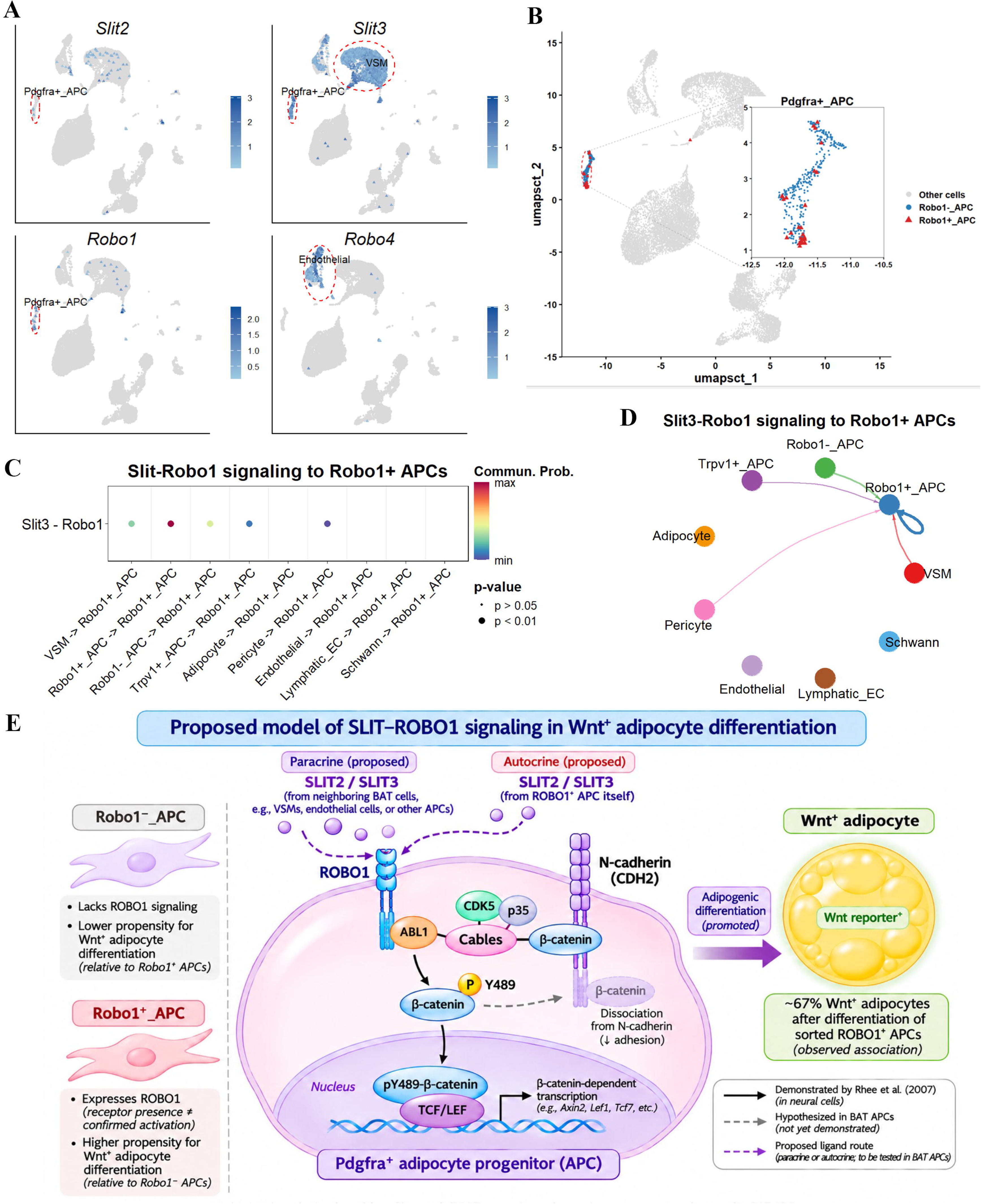
ROBO1^+^ APCs are targets of SLIT3–ROBO1 signaling and co-express components of the SLIT-induced β-catenin signaling complex. (**A**) Feature plots of the SLIT ligands *Slit2* and *Slit3* and the receptors *Robo1* and *Robo4* in iBAT-SVF. Dashed outlines mark the main expressing clusters. (**B**) UMAP showing *Robo1*+_APC and *Robo1*-_APC within *Pdgfra*+_APC, classified by *Robo1* expression. The inset shows an enlarged view of the *Pdgfra*+_APC cluster. (**C**) CellChat analysis of SLIT3–ROBO1 signaling from each cell type to *Robo1*+_APC. Dot color shows communication probability, and dot size shows the *P* value. (**D**) Circle plot of inferred SLIT3–ROBO1 signaling to *Robo1*+_APC. Edge width shows interaction strength, and the loop shows autocrine signaling. (**E**) Proposed model of SLIT–ROBO1 signaling in Wnt^+^ adipocyte differentiation, adapted from the mechanism described in neural cells by Rhee et al., 2007. Paracrine or autocrine SLIT2/3 binds ROBO1, which recruits ABL1. The adaptor Cables links ABL1 to N-cadherin-bound β-catenin. ABL1 then phosphorylates β-catenin at Y489, releasing it from N-cadherin. The released pY489-β-catenin enters the nucleus and activates TCF/LEF-dependent transcription. The diagram was generated with ChatGPT (OpenAI; GPT-6.2 Sol) and verified by the authors.

## Discussion

Increasing the number of beige adipocytes is a promising strategy for treating obesity and type 2 diabetes, and a range of approaches has been explored, including optimized differentiation protocols, genetic modification, pharmacological intervention, and environmental or endogenous stimulation^6,12,44–46^. However, systemic thermogenic drugs often have adverse effects on the cardiovascular and nervous systems^11^, and genetic manipulation is difficult to apply clinically. Autologous cell therapy, in which beige adipocyte precursors are isolated from patients, expanded in vitro, and transplanted back, may avoid these problems and offer a safer route to clinical application^12^. Wnt⁺ adipocytes are attractive candidates for this approach because they initiate the beiging response and improve systemic glucose metabolism when transplanted in mice and, importantly, are very likely present in humans^13^. However, isolating their precursors has not been possible without a specific surface marker.

In this study, an integrated screen of genes up-regulated in Wnt⁺ APCs identified ROBO1 as a candidate cell-surface marker (Fig. 1). RT-qPCR, membrane fractionation, immunocytochemistry, and flow cytometry consistently showed that ROBO1 is present at the plasma membrane of Wnt⁺ but not Wnt⁻ APCs (Fig. 2). Reanalysis of published scRNA-seq data showed that *Robo1* is expressed *in vivo* in a subset of *Pdgfra*⁺ APCs (Fig. 3). Most importantly, Lin⁻ ROBO1⁺ cells sorted from mouse iBAT-SVF gave rise to approximately 65% Wnt⁺ cells after adipogenic induction, whereas Lin⁻ ROBO1⁻ cells gave rise to almost none (Fig. 4). These results establish ROBO1 as a practical marker for enriching Wnt⁺ APCs from primary tissues. ROBO1 thus adds to the existing surface markers of thermogenic adipocyte precursors, such as CD137, TMEM26, and CD81^19,20^, while specifically defining precursors of the Wnt⁺ lineage. Our findings also suggest a possible mechanism linking ROBO1 to the Wnt⁺ fate. In neural cells, SLIT binding to ROBO recruits the adaptor Cables, which links ROBO-associated ABL kinase to N-cadherin-bound β-catenin. ABL then phosphorylates β-catenin at Y489, promoting its nuclear translocation and TCF/LEF-dependent transcription^41^. In BAT, *Slit3* is expressed by APCs and VSM cells (Fig. 5A)^42^, and SLIT3–ROBO1 signaling has been implicated in beiging through sympathetic neurons^30^. We found that ROBO1⁺ APCs are predicted to receive autocrine and paracrine SLIT3 signals (Fig. 5C, D), and co-express *Abl1*, *Cables1*, *Cables2*, and *Cdk5* (Fig. S2A). These observations raise the possibility that SLIT–ROBO1 signaling contributes to the persistent β-catenin activity that defines Wnt⁺ adipocytes, but if the phosphorylation at Y489 of β-catenin similar to that in neural cells warrants future investigation.

Several limitations of this study should be noted. First, candidate screening was based on bulk RNA-seq of clonal APC lines with two replicates per group, although ROBO1 expression was subsequently validated by multiple independent assays. Second, approximately one-third of cells derived from sorted Lin⁻ ROBO1⁺ precursors were not Wnt⁺ (Fig. 4C), suggesting that additional markers may further improve purity. *Robo1* expression was also detected in a small number of pericytes (Fig. 3C, E), whose contribution to the sorted population remains to be determined. Third, the proposed SLIT–ROBO1–β-catenin mechanism is based on transcript co-expression and computational prediction (Fig. 5; Fig. S2A) and has not been tested functionally, for example by SLIT stimulation, ROBO1 loss of function, or detection of pY489-β-catenin. Fourth, only male mice housed at room temperature were analyzed. Future studies will determine whether ROBO1 marks an equivalent precursor population in human adipose tissue, and whether transplantation of sorted ROBO1⁺ precursors can promote beige adipocyte formation and improve metabolic health *in vivo*.

In summary, ROBO1 provides a practical cell-surface marker for isolating Wnt⁺ adipocyte precursors, laying the groundwork for mechanistic studies and potential cell-based therapies for metabolic disease.

## Materials and methods

### Animals

All animal procedures were approved by the Institutional Animal Care and Use Committee (IACUC) of Tulane University (protocol #1818). TCF/Lef:H2B-GFP Wnt reporter mice (strain No. 013752)^40^ were purchased from The Jackson Laboratory and maintained on a C57BL/6J background. Mice were housed at 22 °C on a 12-hour light/dark cycle with free access to standard chow and water. Male mice aged 8–10 weeks were used for all experiments.

### Bulk RNA-seq analysis and identification of candidate cell-surface markers

Bulk RNA-seq was performed on two Wnt⁺ and two Wnt⁻ APC lines. Differential expression analysis was performed using DESeq2^23^. Genes with an adjusted *P* value < 0.001 and |log₂ fold change| > 1 were considered differentially expressed. Representative DEGs were visualized as a heatmap of row-scaled *Z*-scores using the ComplexHeatmap^47^ R package. GO biological process enrichment analysis of the DEGs was performed using ClusterProfiler^48^. To identify candidate cell-surface markers, GO cellular-component annotations for genes up-regulated in Wnt⁺ APCs (adjusted *P* < 0.001, log₂ fold change > 1) were retrieved using the org.Mm.eg.db^49^ and AnnotationDbi^50^ R packages. Of the 732 up-regulated genes, 233 were directly annotated to plasma membrane (GO:0005886), 55 to cell surface (GO:0009986), and 44 to both. The 233 plasma-membrane genes were further evaluated with ProteINSIDE, an integrated platform for protein annotation, GO analysis, secretion prediction, and protein-protein interaction analysis^24^. Protein localization and secretion annotations were considered together with membrane topology information to assess potential extracellular accessibility.

To prioritize candidates based on transcriptomic characteristics, a composite score was calculated for all 233 plasma-membrane genes. The score combined two equally weighted parameters: (1) log₂ fold change between Wnt⁺ and Wnt⁻ APCs and (2) estimated expression abundance in Wnt⁺ APCs. For each gene *i*, Wnt⁺ expression abundance (Eᵢ⁺) was estimated from the DESeq2 base mean (Bᵢ) and log₂ fold change (Lᵢ) as follows:

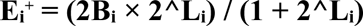

Eᵢ⁺ was transformed as log₂(1 + Eᵢ⁺). Log₂ fold change and transformed Eᵢ⁺ were each normalized by min–max scaling across all 233 candidates:

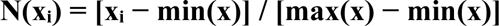

The composite score (Sᵢ) was calculated as:

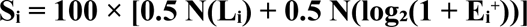

Genes were ranked in descending order of composite score. The 44 genes annotated to both plasma membrane and cell surface were ranked using the same scores, with normalization based on the full 233-gene set. Top-ranked candidates were then evaluated for membrane anchoring, extracellular accessibility, and the availability of antibodies suitable for live-cell staining. Cell-surface expression was assessed experimentally by flow cytometry.

### scRNA-seq analysis

Publicly available scRNA-seq data of the SVF of mouse iBAT^31^ (GEO accession: GSE160585) were reanalyzed. In that study, C57BL/6J mice were housed at 5 °C for 2 or 7 days, at 22 °C (room temperature) for 1 week, or at 30 °C (thermoneutrality). Only the room-temperature samples were included in the present analysis. Doublets were identified and removed with scDblFinder^51^ before downstream analysis. Data were processed with the standard Seurat pipeline^32^, including SCTransform^52^ normalization, principal component analysis, graph-based clustering, and UMAP visualization. Cell types were annotated using canonical marker genes. *Robo1*⁺ cells were defined as cells with at least one *Robo1* raw count (raw count > 0), and *Pdgfra*+_APC were divided into *Robo1*+_APC and *Robo1*-_APC on this basis. Gene expression density and the joint density of co-expressed genes were visualized with Nebulosa^53^. Cell–cell communication was inferred with CellChat^43^ using the CellChatDB.mouse. Because CellChatDB.mouse lacks SLIT3, SLIT3–ROBO1 and SLIT3–ROBO4 interactions were added manually based on published ligand–receptor evidence, and all other interactions used the default database. SLIT3–ROBO1 and SLIT3–ROBO4 signaling were visualized with the netVisual_bubble and netVisual_aggregate functions.

### Isolation of iBAT SVF

iBAT was dissected from TCF/Lef:H2B-GFP mice, minced, and digested in 10 mL of digestion solution containing 1× HBSS (Gibco, 14025092), 3.5% BSA (Gibco, 15260037), and 2 mg/mL collagenase type II (Gibco, 17101015) at 37 °C for 60 min in an orbital shaker (200 rpm, 45° tilt), with tube inversion every 10 min. The digest was filtered through a 100-μm strainer, diluted with 10 mL DPBS, and centrifuged at 500 × *g* for 5 min at 4 °C. The floating adipocyte layer was aspirated, and the SVF pellet was washed with 10 mL DPBS and centrifuged again. Red blood cells were lysed in 3 mL RBC lysis buffer (Invitrogen, 00-4333-57) for 5 min, and the reaction was stopped by adding 7 mL DPBS. After centrifugation, the pellet was washed with 5 mL DPBS to obtain the purified SVF.

### Fluorescence-activated cell sorting

To generate single-cell-derived clonal cell lines, the original Wnt⁺ and Wnt⁻ APC lines were resuspended at 1 × 10⁷ cells/mL in DPBS and single-cell sorted into 96-well plates using a FACSymphony S6 cell sorter (BD Biosciences; Louisiana Cancer Research Center core facility). Clones were induced to undergo adipogenic differentiation (see below) and examined by fluorescence microscopy from day 7. Clones were classified as Wnt⁺ when nuclear GFP colocalized with Hoechst 33342 nuclear staining. Four clones from each group were pooled to minimize clonal variation, and the pooled Wnt⁺ and Wnt⁻ lines were used for all subsequent experiments. For ROBO1 surface staining, live cells (cell lines or iBAT SVF) were stained with LIVE/DEAD Fixable Violet Dead Cell Stain (Invitrogen, L34955) in DPBS for 30 min at room temperature in the dark. Cells were then blocked with 5% BSA in DPBS for 30 min and incubated with rabbit anti-ROBO1 (Abcam, ab256791; 1:500) for 30 min, followed by Alexa Fluor 488-conjugated secondary antibody (Abcam, ab150077; 1:2000) for 30 min. All antibodies were diluted in 5% BSA/DPBS, and incubations were at room temperature. For lineage staining, cells were resuspended in 100 μL DPBS and incubated with APC-conjugated anti-CD31 (BD, 561814), anti-CD45 (BD, 561018), and anti-TER119 (BD, 561033) (1 μL each) for 30 min at 4 °C. Cells were washed, resuspended in 500 μL DPBS, and passed through a cell-strainer cap before analysis or sorting of Lin⁻ (CD31⁻/CD45⁻/TER119⁻) ROBO1⁺ and Lin⁻ ROBO1⁻ cells on the FACSymphony S6. Data were analyzed with FlowJo v10.8.1 (BD Life Sciences).

### Cell culture and *in vitro* adipogenic induction

Freshly isolated iBAT SVF cells, sorted cells, or APC lines were seeded at 4 × 10³ cells/cm² in Dulbecco’s Modified Eagle Medium (DMEM) (Gibco, 11-965-092) supplemented with 10% FBS and 1% penicillin–streptomycin, and cultured at 37 °C with 5% CO₂. When cells reached 100% confluency, adipogenic differentiation was induced with the MesenCult Adipogenic Differentiation Kit (Mouse) (STEMCELL Technologies, 05507). The medium was refreshed every 48 hours, and cells were harvested or imaged on day 9.

### RNA preparation and quantitative RT-PCR

Total RNA was extracted from cells using the RNeasy Plus Mini Kit (Qiagen, 74134) according to the manufacturer’s instructions, and its concentration and purity were measured with a NanoDrop spectrophotometer (Thermo Scientific). cDNA was synthesized from 500 ng of total RNA using the RevertAid First Strand cDNA Synthesis Kit (Thermo Scientific, K1622). Quantitative PCR was performed with iTaq Universal SYBR Green Supermix (Bio-Rad, 1725124) and gene-specific primers (Table S1) on a C1000 Touch thermal cycler equipped with a CFX96 Real-Time System (Bio-Rad). Relative expression was calculated using the 2^−ΔΔCt^ method^54^, with *Gapdh* as the reference gene.

### Western blotting

Membrane and cytosolic protein fractions were isolated from 2 × 10⁶ cells using the Mem-PER Plus Membrane Protein Extraction Kit (Thermo Scientific, 89842), and protein concentration was measured with the Pierce BCA Protein Assay Kit (Thermo Scientific, 23227). Samples (150 μL of each fraction) were mixed with 50 μL of 4× loading buffer (Thermo Scientific, NP0007) and denatured overnight at room temperature. Proteins (10 μg per lane) were separated by SDS-PAGE on precast gels (Invitrogen, NW04127BOX) and transferred to 0.22-μm nitrocellulose membranes (LI-COR Biosciences, 926-31092). Membranes were blocked for 1 hour in Tris-buffered saline containing 0.1% Tween 20 (TBST) and 5% BSA, and incubated overnight at 4 °C with primary antibodies against ROBO1 (Abcam, ab256791; 1:2000), Na⁺/K⁺-ATPase (Abcam, ab76020; 1:100,000), or β-actin (Santa Cruz, sc-47778; 1:5000). After washing with TBST, membranes were incubated for 1 h with IRDye 800CW- or IRDye 680RD-conjugated secondary antibodies (LI-COR Biosciences; 1:5000) and imaged on an Odyssey Imaging System (LI-COR Biosciences).

### Immunocytochemistry

Cells seeded on plates were fixed with 4% paraformaldehyde for 15 min, permeabilized with 0.1% Triton X-100 in DPBS for 10 min, and blocked with 5% BSA in DPBS for 1 hour at room temperature. Cells were then incubated overnight at 4 °C with mouse anti-ROBO1 (clone 10E2; Thermo Scientific, MA5-36105; 1:200) or anti-HTR7 (Thermo Scientific; PA1-41122; 1:300) in DPBS with 5% BSA. After three DPBS washes, cells were incubated for 1 hour at room temperature with Alexa Fluor 488-conjugated goat anti-mouse IgG (H+L) cross-adsorbed secondary antibody (Invitrogen, A-11001; 1:500). Nuclei were counterstained with Hoechst 33342 (1:2000 in DPBS) for 5 min, and cells were imaged in DPBS using a Leica DMLB fluorescence microscope (Leica Microsystems).

## Author Contributions

Conceptualization, C.G. and Y.C.; methodology, C.G.; validation, C.G. and Y.C.; formal analysis, C.G. and Q.T.; investigation, C.G.; resources, Y.C.; writing—original draft preparation, C.G. and Q.T.; writing—review and editing, C.G., Q.T., L.L. and Y.C.; supervision, Y.C.; funding acquisition, Y.C.

## Funding

This work was supported by a Carol Lavin Bernick Faculty Grant from Tulane University, the John L and Mary Wright Ebaugh Endowed Chair Fund, and a grant (R01DK128907) from the NIH to Y.C.

## Acknowledgements

We thank Drs. Zhi Liu, Tian Chen and Sicheng Zhang for generating the RNA-seq data used in this study. We thank Dr. Dorota Wyczechowska, Dr. Timothy Kayes and the Cellular Immunology & Immune Metabolism Core (CIMC) at the Louisiana Cancer Research Center (LCRC) for assistance with flow cytometry and cell sorting.

## Competing interests

The authors declare no competing interests.

## Notes

https://www.ncbi.nlm.nih.gov/geo/query/acc.cgi?acc=GSE160585

https://www.ncbi.nlm.nih.gov/geo/query/acc.cgi?acc=GSE164747

### Competing Interest Statement

The authors have declared no competing interest.

