## Supplementary figures and images for "ROBO1 surface expression identifies and enriches Wnt^+^ adipocyte precursors"

### Supplementary Figure 1

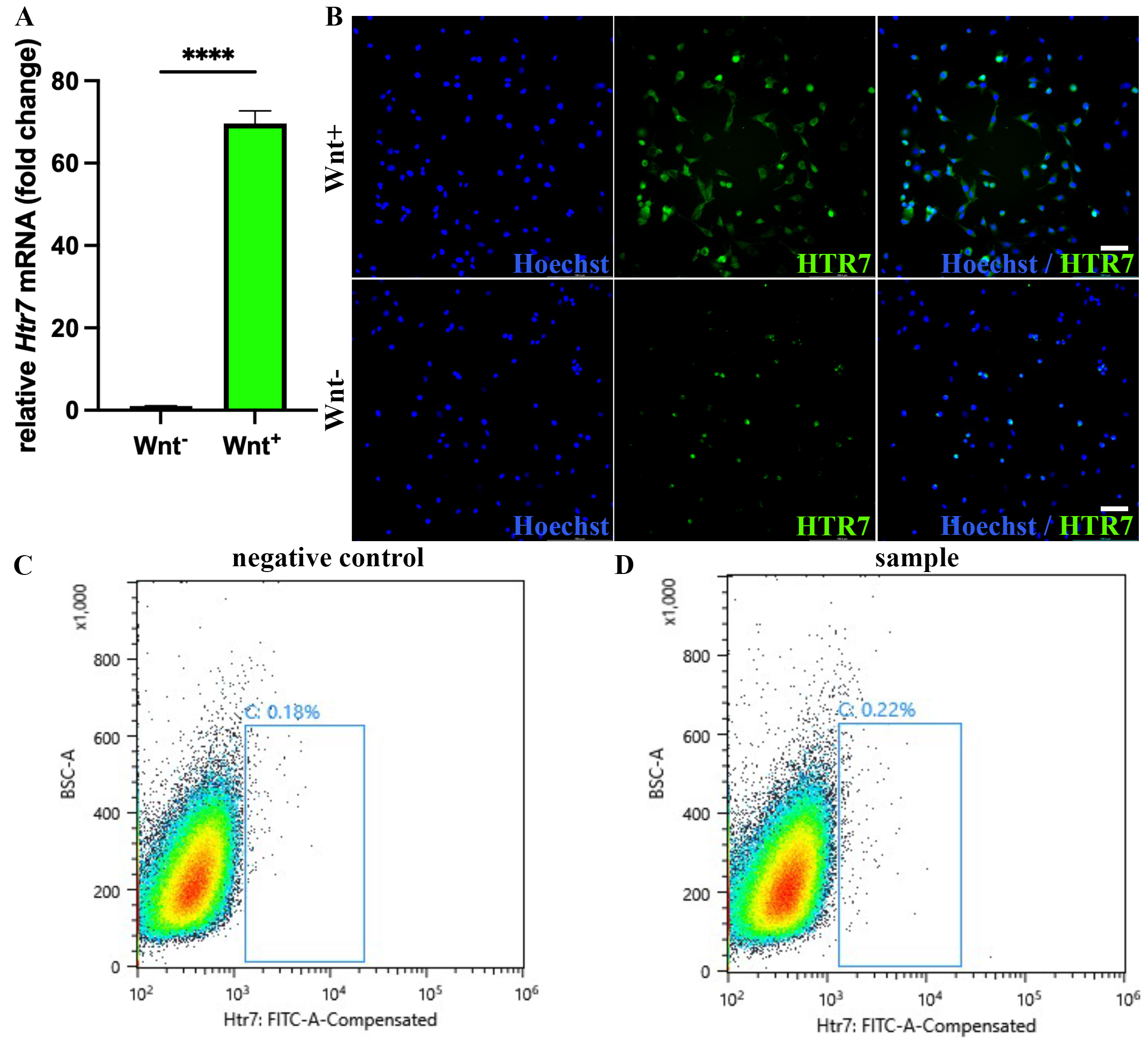

### Supplementary Figure 2

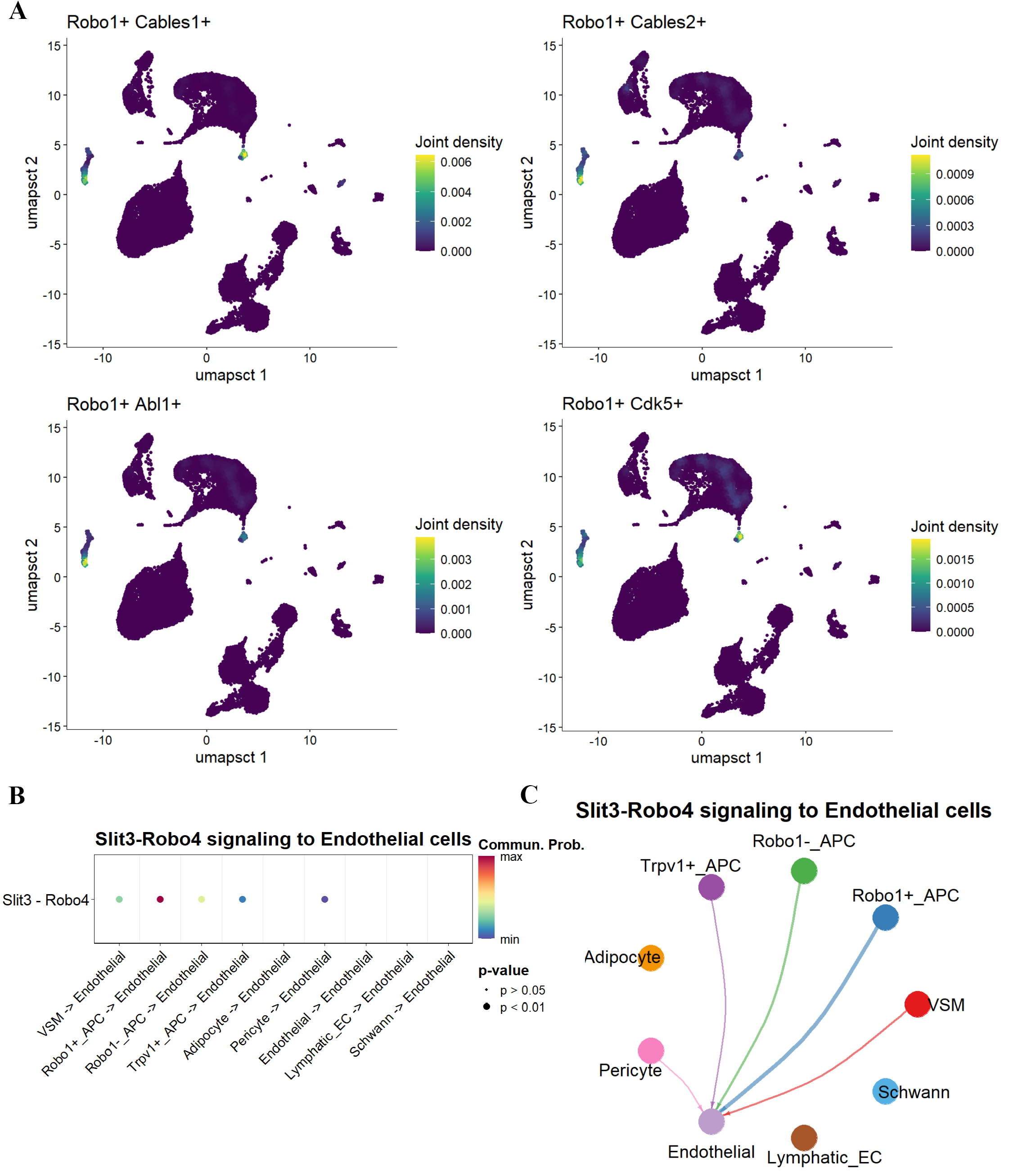
