## Supplementary Figure Legends for "ROBO1 surface expression identifies and enriches Wnt^+^ adipocyte precursors"

**Supplementary Figure 1**. **HTR7 is expressed in $Wnt^+$ APCs but is not detected at the cell surface**. (**A**) RT-qPCR analysis of *Htr7* mRNA in $Wnt^+$ and $Wnt^-$ APCs. (**B**) Representative immunocytochemistry images of HTR7 (green) in $Wnt^+$ and $Wnt^-$ APCs. Nuclei were counterstained with Hoechst 33342 (blue). (**C**, **D**) Representative flow cytometry plots of HTR7 surface staining in $Wnt^+$ APCs, showing side scatter (BSC-A) against HTR7 fluorescence (FITC). Gates show the percentage of $HTR7^+$ cells in the negative control (**C**) and the stained sample (**D**). Scale bars, 100 μm. n = 3 independent experiments for all panels. Data are shown as mean ± SEM. $****P < 0.0001$, unpaired Student's *t*-test.

**Supplementary Figure 2. Co-expression of *Robo1* with Cables–Abl complex components, and validation of CellChat analysis using the established SLIT3–ROBO4 axis**. (**A**) Joint kernel density estimation of *Robo1* with *Cables1*, *Cables2*, *Abl1*, and *Cdk5* in iBAT-SVF, showing co-expression in *Pdgfra*+_APC (related to Figure 5). (**B**) CellChat analysis of SLIT3–ROBO4 signaling to endothelial cells. Dot color shows communication probability, and dot size shows the *P* value. (**C**) Circle plot of inferred SLIT3–ROBO4 signaling to endothelial cells. Edge width shows interaction strength.
