## Supplementary Table S1 for "ROBO1 surface expression identifies and enriches Wnt^+^ adipocyte precursors"

**Table S1. Primer sequences for RT-qPCR**

| Gene | Primer Sequences |
| --- | --- |
| *Robo1* | Forward: 5'-GAGCCTGCTCACTTTTACCTC-3' |
| | Reverse: 5'-GGTCTGAAGGGTGTTCAACAAT-3' |
| *Htr7* | Forward: 5'-CCGACCTCTACGGCCATCT-3' |
| | Reverse: 5'-TCTCGACTCTGCCATAGTTGAT-3' |
| *Gapdh* | Forward: 5'-AGGTCGGTGTGAACGGATTTG-3' |
| | Reverse: 5'-TGTAGACCATGTAGTTGAGGTCA-3' |
